# LIVE IMAGING AND CRYO-ELECTRON TOMOGRAPHY REVEAL FLAGELLAR VANES ACROSS CHOANOFLAGELLATE LINEAGES: FUNCTION AND EVOLUTION IMPLICATIONS

**DOI:** 10.64898/2026.12.22.776067

**Authors:** Thomas Kiørboe, Diede de Haan, Sei Suzuki-Tellier, Cristiana Sigona, Cédric Berney, Margarita Skamnelou, Florian Wollweber, Daniel J. Richter, Yana Eglit

**Affiliations:** DTU Aqua, Technical University of Denmark, Henrik Dams Allé, Building 202, DK-2800 Kgs. Lyngby, Denmark; European Molecular Biology Laboratory, Grenoble, France; Institut de Biologia Evolutiva (CSIC-Universitat Pompeu Fabra), Passeig Marítim de la Barceloneta 37-49, 08003 Barcelona, Spain; Department of Biology, University of Victoria, Victoria, BC, Canada; Department of Molecular and Cellular Biology, University of Geneva, 24 rue du Général-Dufour, 1211 Genève 4, Switzerland

## Abstract

Choanoflagellates are the closest known living relatives to animals. They are unicellular and colonial filter feeders that generate flow through a microvillar collar via the slow (compared to other flagellates) beating of a flagellum. Based on observations and fluid dynamic modelling, it has been suggested that the flagellum must be equipped with a vane (‘wing’) to generate flow of the observed magnitude, as has been found in sponge choanocytes. However, despite prior efforts, a vane had only been observed in a few species from one of the two major groups of choanoflagellates. Here, we report live imaging of vanes in choanoflagellates from both choanoflagellate groups, as well as in one representative potentially outside these two lineages. We further confirm the presence of vanes with cryo-electron tomography. We show that the vane spans the entire width of the collar, as originally predicted, and we demonstrate how 3-dimensional flexibility of a vane with parallel sides can span the width of the cone-shaped collar. We further show how a lorica – an extracellular structure found exclusively and ubiquitously in one lineage of choanoflagellates – stabilizes the collar, as originally predicted, which helps increase prey capture efficiency. The presence of vanes in all major choanoflagellate groups suggests that a vane-collar complex existed in the ancestral choanoflagellate and is consistent with homology of the vane-collar complex in choanoflagellates and sponge choanocytes, supporting the hypothesis that the last common ancestor of animals possessed a filter-feeding cell type with a collar and a flagellar vane.

**Significance:** Choanoflagellates, unicellular organisms and the closest living relatives of animals, use their flagellum to drive water through a fine-meshed filter that retains prey. Previous hydrodynamic analyses suggested the presence of a flagellar vane (’wing’), like the one found in the feeding cells of sponges, and a pumping mechanism different from that previously assumed. However, vanes had only been observed in a few species from a single group of choanoflagellates. Here, we demonstrate vanes in species from all groups and show that they behave as predicted. Their widespread occurrence suggests that the vane-filter system was present in the last common ancestor of choanoflagellates, while its similarity to that in sponges further suggests its presence in the last common ancestor of animals.

---

Choanoflagellates are the closest known living relatives of animals. Their striking resemblance to sponge choanocytes has led to the suggestion that these cell types are homologous, thus proposing that sponges can provide key information to reconstruct the early evolution of multicellularity and animals (1–3). Choanoflagellates are unicellular protists equipped with a single apical flagellum that is surrounded by a ‘collar’ filter consisting of closely spaced microvilli (Fig. 1). The beating flagellum drives a feeding current through the filter, where bacterial prey is retained and transported to the cell body for phagocytosis (4, 5). The sponge choanocyte has a similar structure and function and is the pumping and filtering unit of sponges (6). The sponge flagellum is equipped with a vane, a ribbonlike structure that is oriented perpendicular to the beat direction of the flagellum and attached to the two sides of the collar (7–10). The vane is essential to the functioning of the sponge pump (11).

**Fig. 1.**
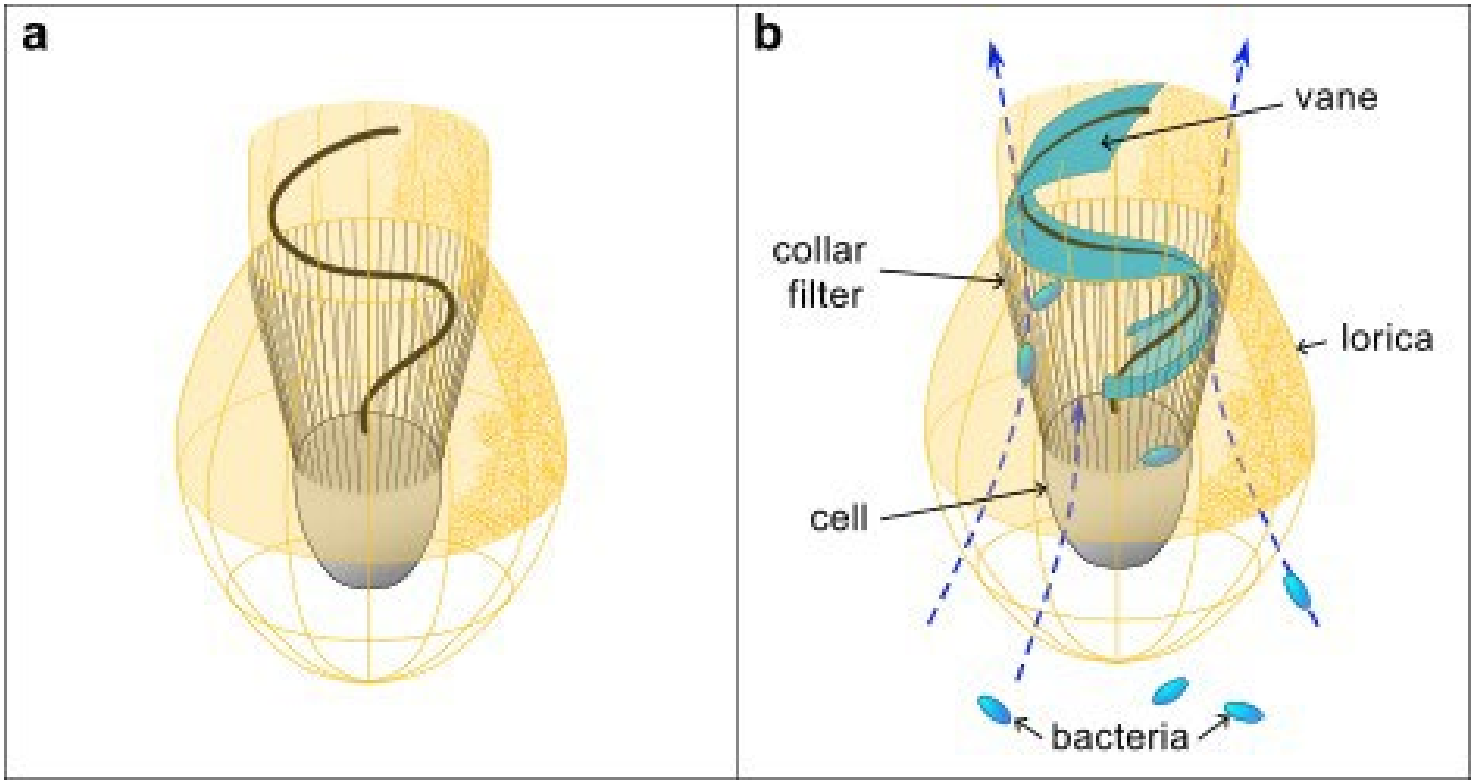
Schematic drawing of *Diaphanoeca grandis*, a loricate choanoflagellate, with (a) and without (b) a vane on the flagellum (panel a modified from (5)). The flagellum is surrounded by a collar of microvilli, and the cell is within a lorica, an exoskeleton assembled from siliceous costal strips. In some species, including *D. grandis*, the anterior part of the lorica is covered by a diaphanous mesh. The direction of fluid flow generated by the beating of the flagellum is indicated with red dashed lines and arrows.

Analyses of the fluid dynamics of filter feeding in choanoflagellates all assumed a naked flagellum (4, 5, 12, 13). However, in Nielsen et al. (14) we analyzed filter feeding in the loricate *Diaphanoeca grandis* and seven other choanoflagellates and found that a naked flagellum in 6 of the species would be unable to produce sufficient force to overcome the resistance of the collar filter to produce clearance rates and flow rates though the collar filter consistent with observations. They therefore suggested a near-universal presence of a vane in filter-feeding choanoflagellates and proposed a fundamentally different pumping mechanism that requires the vane to be in direct contact with the collar filter.

The existence of vanes on choanoflagellate flagella was first noted when Petersen and Hansen (15) demonstrated a ca. 2 µm broad vane consisting of fine fibers on either side of the proximal 2/3 portion of the flagellum in the freshwater choanoflagellate *Codosiga botrytis* as verified by (16)Later, Leadbeater (17) identified a 1.3 µm broad vane on either side of the flagellum in the freshwater choanoflagellate *Salpingoeca amphoridium* (=*Salpingoeca punica*), and only years later were vanes identified in two marine choanoflagellates: *Monosiga brevicollis* (9) and *Salpingoeca rosetta* (18). All of the above observations were performed on choanoflagellates from one of the two currently described lineages of choanoflagellates, the craspedids (Fig. 2), thus bringing into question the universal occurrence of vanes and their presence in the last common ancestor of choanoflagellates (17, 19). In all cases, the vanes observed were relatively broad, possibly spanning the width of the collar, as is the case in the more robust vanes found in sponge choanocytes (9).

**Fig. 2.**
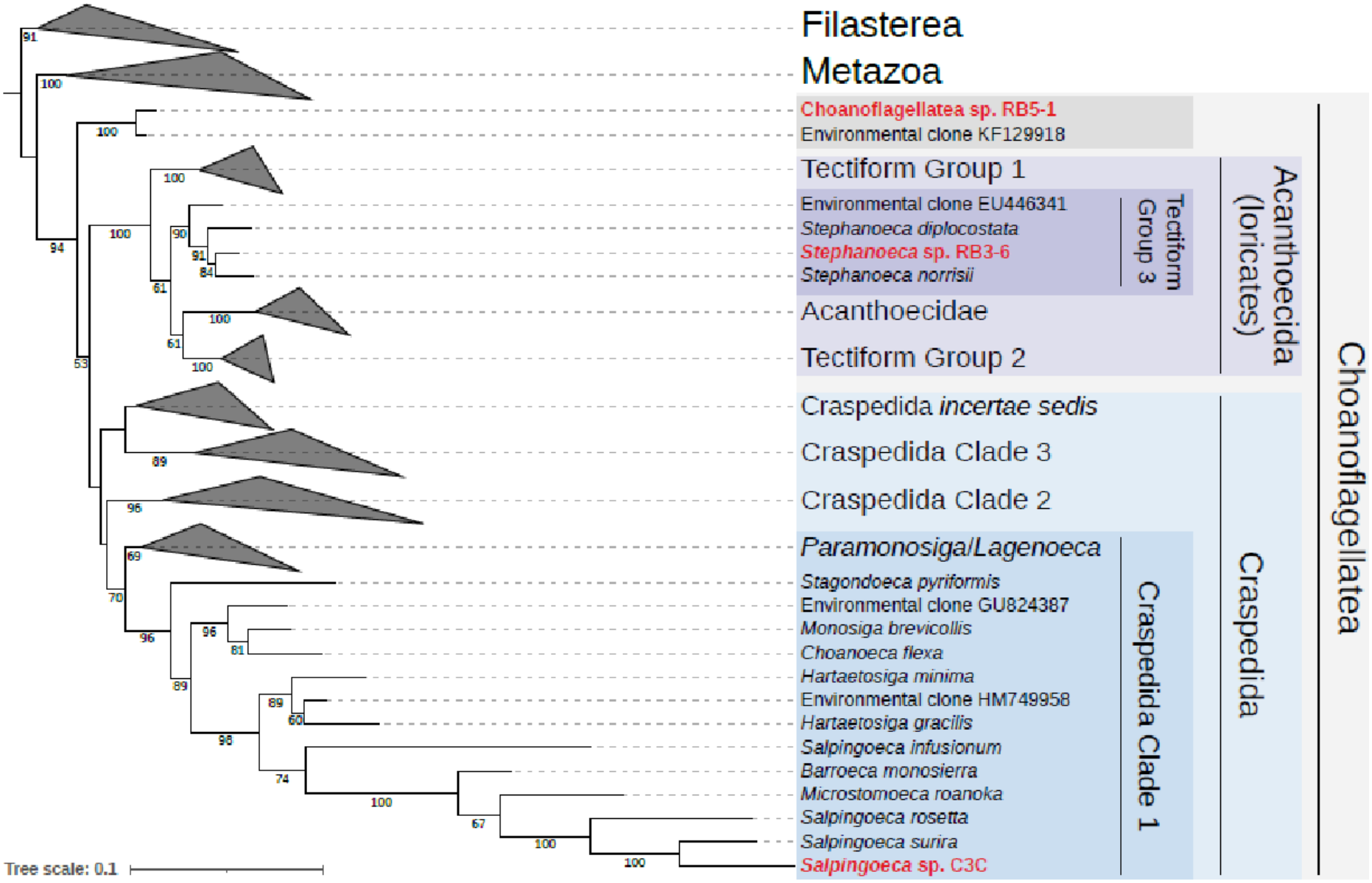
Phylogenetic tree of choanoflagellates including the three new strains in this study (red). Maximum likelihood tree inferred from the 18S small subunit ribosomal gene sequence (1600 unambiguously aligned positions). Bootstrap support values above 50% are shown at each node (250 replicates). Metazoa (animals) and Filasterea are used as outgroups. Branch length represents substitutions per site. Triangles represent multiple species that are grouped together for clarity; the same phylogenetic tree with all species shown is in *SI Appendix* Fig S2, and underlying data sources in *SI Appendix* Table S1

Through live imaging and cryo-electron tomography (cryoET), we demonstrate the presence of broad vanes in 3 species of newly isolated marine choanoflagellates. Live cell imaging suggests that vanes span the width of the collar in 2 of the species and operate as predicted by fluid mechanical considerations (14, 20). The existence of vanes in representatives of both currently described major choanoflagellate lineages and in one representative potentially outside these two lineages suggest that a flagellar vane is an ancient trait, likely found in all or most choanoflagellates, and possibly shared with sponges.

## Results

We recently isolated three strains of choanoflagellates: RB3-6, C3C, and RB5-1, and sequenced their 18S ribosomal RNA genes. None of the three sequences corresponded to those of previously described choanoflagellates. Two of the species fall into currently described major clades of choanoflagellates: C3C is found within the Craspedida, while RB3-6 branches within the Acanthoecida (Fig. 2, *SI Appendix* Fig. S2). RB5-1, in contrast, does not branch with strong support within either group and thus potentially represents one of the numerous undescribed lineages of choanoflagellates currently known only from sequencing data (21). Of the two major lineages, the Acanthoecida are characterized by having a lorica, an exoskeleton consisting of siliceous costal strips, within which the cell is located (Fig. 1, Movie S1), whereas the Craspedida instead may possess an organic extracellular structure known as the theca. For convenience and based on their phylogenetic relationships to known species, we hereafter refer to the three strains as *Stephanoeca* sp. RB3-6, *Salpingoeca* sp. C3C and Choanoflagellatea sp. RB5-1.

### Live imaging

Live imaging revealed broad vanes on the flagella of all three species, most clearly seen on individuals of *Stephanoeca* sp. RB3-6, but vanes can also be seen in both *Salpingoeca* sp. C3C and Choanoflagellatea sp. RB5-1 (Fig. 3, Movies S1-4).

**Figure 3.**
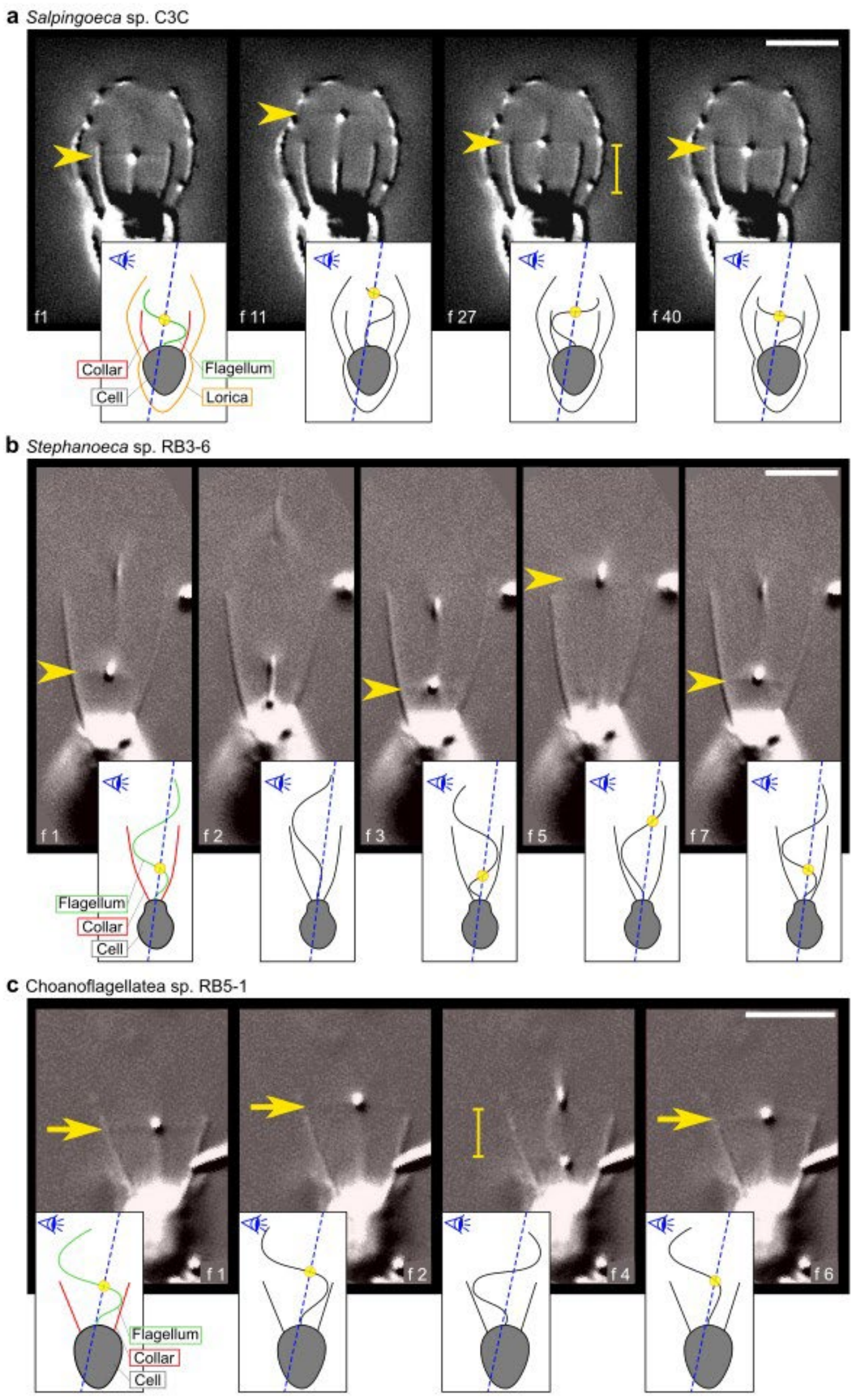
Visualization of the flagellar vane in three different choanoflagellates species with DIC light microscopy: a) *Stephanoeca* sp. RB3-6; b) *Salpingoeca* sp. C3C; and c) Choanoflagellatea sp. RB5-1. Images have been extracted from live-imaging video recordings of cells with the axial plane slightly oblique relative to the focus plane, while the flagellar beating plane is perpendicular to the focus plane. Each row of image sequences represents a beat cycle. The flagellar vane (yellow arrow) is observed as a faint band across the width of the collar. In addition, a light oval shape develops between the two proximal white dots, only when the flagellum beats towards the camera (yellow bar). A schematic drawing at the bottom of each image depicts the point of view perpendicular to the focus plane (blue dashed line) of the microscopic observations (blue eye icon). The yellow dot indicates the instant when the vane is best visible: entering the focal plane at an approximate straight angle. The frame number (‘f’) is annotated at the bottom of each image for sequence reference. Scale bars on right panels = 5 µm.

In the loricate *Stephanoeca* sp. RB3-6, the collar filter is about 1 cell length high and widens away from the cell body, while the lorica extends another ∼2/3 of a cell length further away from the cell body (Fig. 1a, Movie S1). The flagellum does not extend beyond the lorica and beats with one full wave. The vane can be seen when cells are viewed from the side, and the viewing angle is perpendicular to the plane of the vane. In this view, the flagellum can be seen as a white dot and the vane as a vague light band moving away from the cell body as the flagellum and the vane moves through the focal plane of the camera (Movie S1). The vane spans the entire width of the collar even at its broad distal end and appears to run along the entire length of the flagellum. If the vane has constant width along the flagellum – as reported for all species belonging to Craspedida (18, 19) – this implies that the vane must flex at its proximal section, not only with the bending of the flagellum, but also perpendicular to the bending plane since the collar has the shape of a truncated cone. This is in fact the case. The vague ring forming between the two proximal positions where the flagellum is in focus is where the bulging vane intersects the focal plane (Fig. 3a, frame 27, Movie S2). The ring forms only every 2^nd^ time the flagellum is in focus, namely when the flagellum moves towards the camera but not when it moves away. The collar, but not the lorica, moves somewhat as the flagellum beats towards its sides (Movie S5).

The two non-loricate choanoflagellates, *Salpingoeca* sp. C3C and Choanoflagellatea sp. RB5-1, have similar structure and behavior (Fig. 3b,c, Movies S3-4). The collar in both species is longer than in *Stephanoeca* sp. RB3-6, a bit more than one cell length, and the flagellum is also considerably longer, about 2 cell lengths. The flagella in both species beat with one full wave. The vane of Choanoflagellatea sp. RB5-1 spans the entire width of the collar, and a vague ring resulting from the bulging of the vane can also be seen in this species (Fig. 3c, frame 4, Movie S3). The vane in *Salpingoeca* sp. C3C seems not to span the full width of the collar but extends longitudinally beyond the collar and may extend the full length of the flagellum, while a vane in Choanoflagellatea sp. RB5-1 cannot be seen beyond the collar. The beating flagellum rocks the entire cell, and the deformation of the collar during beating is more pronounced in these two species than in the loricate *Stephanoeca* sp. RB3-6 (Movie S5).

The three species beat their flagella at frequencies between 15-25 Hz, similar to those of other choanoflagellates, but significantly slower than that observed in other flagellates (Fig. 4; *SI Appendix* Table S2).

**Fig. 4.**
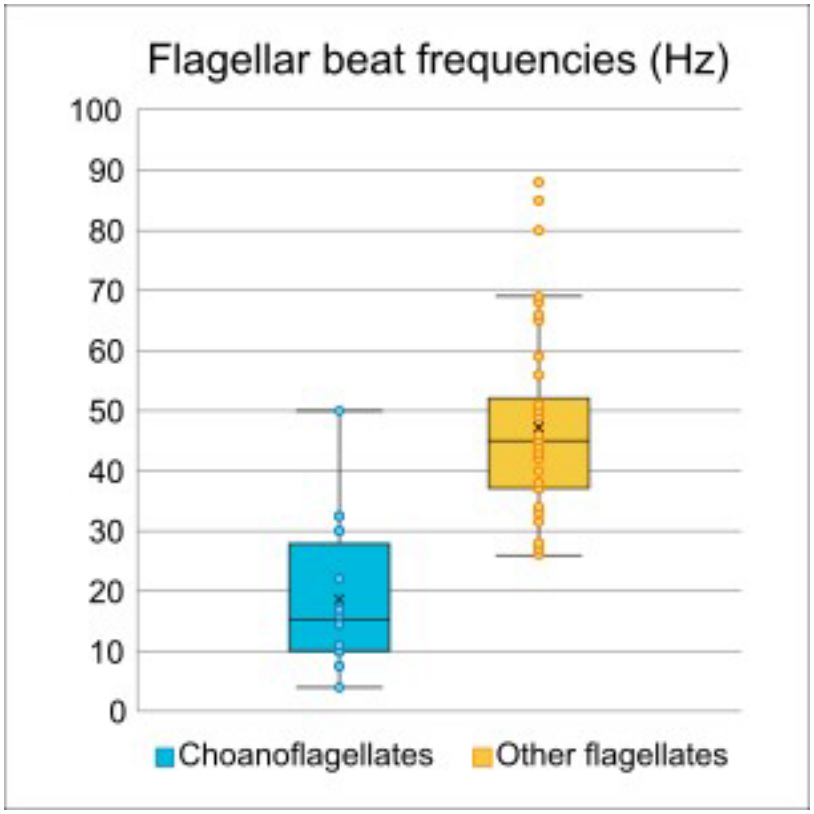
Box and whisker plot of the distribution of flagellar beat frequencies among choanoflagellates and other flagellates. The “x” symbol represents the mean of the distribution and the horizontal line within each box the median. Data in *SI Appendix* Table S2.

To supplement the videos, we live-stained cells with poly-L-lysine. Staining highlighted the presence of various extracellular coverings across the three species but did not reveal a flagellar vane in any of the species (*SI Appendix* Fig. S1).

### Ultrastructure imaging

We next aimed to acquire ultrastructural evidence for the presence of flagellar vanes. Vanes were not visible in scanning electron microscopy (SEM) images obtained by two different preparation methods: osmium tetroxide fixation in the presence of DMSO (9) or glutaraldehyde fixation (Fig. 5). We therefore attempted to visualize vanes by cryoET in a near-native state, as previously described for *Salpingoeca rosetta* (18).

**Fig. 5.**
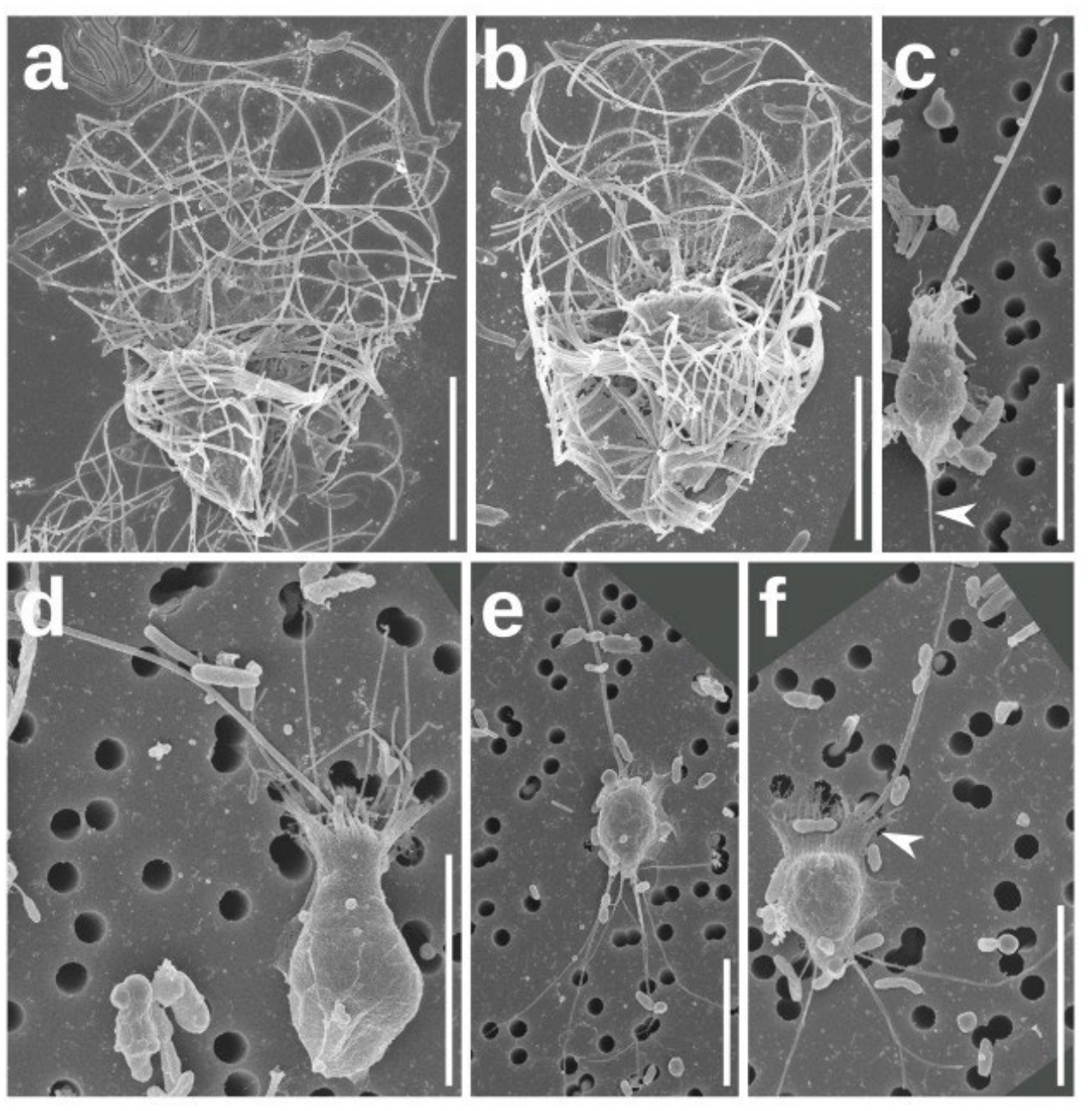
Scanning electron microscopy (SEM) images of the three choanoflagellate strains, none showing evidence for the presence of a vane. (A-B) The loricate *Stephanoeca* sp. RB3-6, fixed with a mixture of osmium tetroxide and DMSO. The cell body is found within the lorica constructed from a series of siliceous costal strips. The microvillar collar and the flagellum were preserved during SEM preparation, but the vane was not. (C-D) The craspedid *Salpingoeca* sp. C3C, fixed with glutaraldehyde, showing the collar and the flagellum, which lacks a vane. The organic cup-shaped theca is shown with a pedicel in panel C (white arrowhead), and without a pedicel in panel D. (E-F) The unaffiliated strain Choanoflagellatea sp. RB5-1, fixed with glutaraldehyde, showing a fine, close-fitting structure surrounding the cell body, the collar of microvilli (panel F only, white arrowhead) and the flagellum without a vane. Both cells possess numerous filopodia emerging from the side of the cell opposite the flagellum. Scale bar in all panels: 5 µm.

In *Stephanoeca* sp. RB3-6, the lorica (costal strips indicated by white arrowheads in Fig. 6a and Fig. S3b-c) led to an increased ice thickness over the enclosed cell and flagellum, so that only regions near the lorica’s edge were thin enough for direct cryoET imaging. Acquisition was therefore largely confined to the distal flagellar tip (Fig S3 a-b). Of the 25 tomograms from 18 cells, 14 cover the distal tip, where the vane forms a highly ordered ladder-like mesh that extends from the tip in a radial array (Fig 6a-c, Fig S3c, Table S3-4). The vane width could not be measured as it extended beyond the field of view. In 9 cells it was possible to image more proximal parts of the flagellum, up to 10 µm from the tip (Fig S3 a-b, d-e). These 11 tomograms generally have thicker ice and poorer contrast, but filaments projecting from the flagellum could be distinguished in all but one. In five of those tomograms the vane filaments are not interconnected, resembling the “wispy” filaments reported in a subset of *S. rosetta* tomograms (18) (Fig S3 d). In the remaining five, a diamond-shaped mesh like that of *Salpingoeca* sp. C3C (see below) was resolved more than 2.5 µm from the tip (Fig S3 e).

**Fig. 6.**
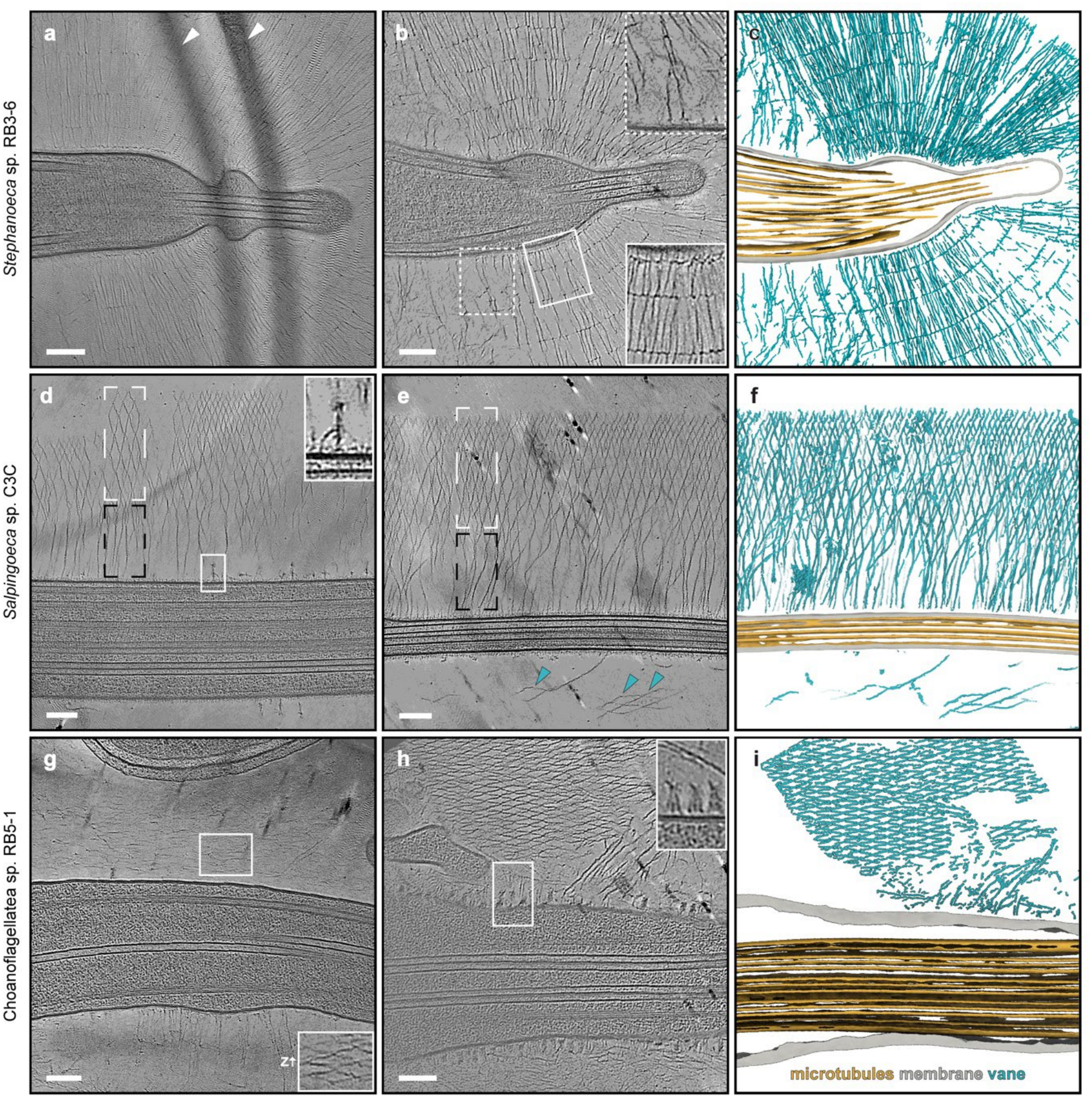
The flagellar vane imaged by cryoET in three choanoflagellate species. Shown are tomographic slices (a-b, d-e, g-h) and corresponding segmentations (c,f,i; vane filaments, teal; axonemal microtubules, yellow; membrane, grey). Solid white boxes mark the x–y position of insets, insets are taken from nearby z-slices where the structure is clearer. **a-b**, Distal flagellar tips of two *Stephanoeca* sp. RB3-6 cells. Vane filaments radiate from the tip in a planar array and are cross-linked into a ladder-like mesh (**b**, lower inset, rotated to align the filaments). Slightly more proximally, filaments emerging from the flagellum form a less ordered mesh (**b**, upper inset, rotated 180°). White arrowheads in **a** indicate costal strips of the siliceous lorica. **c**, Segmentation of b. **d-e**, two positions along the flagellum of one *Salpingoeca* sp. C3C cell (positions in Fig. S3g). Close to the membrane, vane filaments are loosely arranged (black dashed boxes), further out they branch and join neighboring filaments to form a sheet of diamond-shaped meshes with their long axes perpendicular to the flagellar axis (white dashed boxes). Inset in **d**, barb-like structure at the flagellar membrane, resembling the barbs described in *S. rosetta* (18).Teal arrowheads in **e**, diamond mesh lying parallel to the flagellar axis. **f**, Segmentation of e. **g, h**, Flagella of two Choanoflagellatea sp. RB5-1 cells, each with a mesh lying parallel to the flagellar axis (g, boxed region and inset). Inset in h, putative barb-like structures at the flagellar membrane, different in morphology from those in d. **i**, Segmentation of h. Dark spots with bright halos (e, h) are gold fiducials. See Movies S6-8 for stacks of the tomograms and corresponding segmentations in **b-c**, **e-f**, **h-i**. Scale bars: 100 nm.

Unlike in *Stephanoeca* sp. RB3-6, a large part (up to 22 µm) of the *Salpingoeca* sp. C3C flagellum was accessible for imaging (Fig. S3f-j). A vane was resolved in all 6 examined cells and imaged in 22 of 26 tomograms along the full length of the visible flagellum (Fig. 6d-f), consistent with live imaging (Fig. 3b). Close to the flagellar membrane, the vane consists of loosely arranged filaments that emerge bilaterally (Fig. 6d, e, black dashed boxes; Fig. S3h, i), resembling the unconnected filaments in proximal *Stephanoeca* sp. RB3-6 tomograms (Fig. S3 d). Further out, these filaments branch and join neighboring filaments to form a highly ordered sheet of diamond-shaped meshes, with their long axes perpendicular to the flagellar axis, as described for *S. rosetta* (18) (Fig. 6 d-f, white dashed boxes). In six of the 22 tomograms with a vane, the filaments bent a few tens of nanometres from the membrane, towards either the tip or the base, so that the mesh lay parallel to the flagellar axis rather than extending away from it, consistent with a folded vane (Fig. 6e, teal arrowheads, Fig. S3h-i). The vane extends 544 ± 62 nm from the flagellar surface (n = 24 measurements in 8 tomograms from 6 cells, range 460–632 nm) and thus seems not to span the width of the ∼4 µm wide collar, consistent with live imaging. A vane was resolved on both sides of the flagellum in 17 tomograms and on one side only in 5. Of the four tomograms without a resolvable vane, two were collected at a flagellar tip and the other two more proximally (Fig. S3j).

The long flagellum of Choanoflagellatea sp. RB5-1 tapers gradually towards the tip (Fig. S3 l–n). We did not resolve an intact, extended vane in this species. Of 71 tomograms from 30 cells, 63 showed either no filaments at the flagellar surface (23 tomograms; Fig. S3 m) or only isolated filaments (40 tomograms; Fig. S3 n). Two tomograms from two cells show a clear mesh lying parallel to the flagellar axis (Fig 6 g-h), resembling the partially bent or folded vane seen in a small subset of C3C and RB3-6 tomograms (Fig. 6e, Fig. S3e, h-i) and matching the variable orientation reported for the *S. rosetta* vane (18). Additionally, we found two small regions of filaments forming an ordered mesh with no resolvable connection to the flagellum, (Fig. S3o) and four poorly resolved putative mesh structures. Thus, although no extended vane was resolved in Choanoflagellatea sp. RB5-1, several tomograms contain mesh-like structures at or near the flagellum that resemble those in the other two species and are consistent with a vane.

## Discussion

Nielsen et al. (14) proposed a mechanism of the choanoflagellate filter pump on the assumption that the flagellum is equipped with a vane that spans the entire width of the collar: the vane would then function as an undulating sheet or diaphragm that squeezes water out of the collar opening by a mechanism resembling the principle of a peristaltic pump and consequently pulling water in through the collar filter. However, a vane had not been observed in their model species, the loricate *Diaphanoeca grandis*, nor in most other choanoflagellates.

Here we document the presence of a vane in three phylogenetically distant species of choanoflagellates that in two of the species spans the entire width of the collar. We also reconcile the apparent contradiction between the cone shape of the collar and observations of vanes with parallel sides (17) yet spanning the width of the microvilli collar at both its proximal and distal end, by demonstrating how the vane is flexible in three dimensions. Thus, our observations through live imaging support the proposed pumping mechanism in two of the species. The clearance rate estimated for *Salpingoeca amphoridium*, one of the species examined by Nielsen et al (14), did not require a vane spanning the collar, consistent with the narrower vane found in the related *Salpingoeca* sp. C3C.

The analysis of flagellum beat frequencies in choanoflagellates shows that they are on average lower by a factor of 2.5 than typical beat frequencies of other flagellates (Fig. 5). The force that a vaned flagellum produces is a factor about 5 times higher than the force produced by a naked flagellum with similar wave patterns and dynamics, which is sufficient (and required) to squeeze fluid through the collar filter at the observed rate (14, 22). This difference in flagellum beat frequencies makes sense considering the proposed pumping mechanism. The joint evidence suggests that vanes are widespread among choanoflagellates and that a flagellar vane is an ancient trait that characterized the last common ancestor of choanoflagellates.

Our live imaging also supports another prediction of fluid dynamic modelling, namely the role of the lorica exoskeleton in reducing the deformation and sideways motions of the collar filter, thereby increasing capture efficiency by reducing the wash-out of prey captured on the collar filter (20). Other proposed functions of the lorica, e.g., that it reduces swimming speed and increases filtering rate (5, 17) are not supported by fluid dynamic analyses (20).

Vanes have been notoriously difficult to visualize in choanoflagellates using various electron microscopy techniques despite many attempts (17), and they were also not visible in our two different SEM preparations (Fig. 4), nor following poly-L-lysine staining of living cells.

However, cryoET has recently been successfully used to demonstrate vanes in *Salpingoeca rosetta* (18) and allowed us to verify the existence of vanes in all three species examined here. The cryo-tomograms revealed both a conserved mesh architecture (diamond shaped mesh), as well as an additional species-specific assembly mode in *Stephanoeca* sp. RB3-6, where we also observed a ladder-like structure radiating from the distal tip. The sparse occurrence of putative vane structures in cryo-tomograms of Choanoflagellatea sp. RB5-1 may reflect the vane’s restriction to the collar region, which is inaccessible to direct cryo-ET imaging. This localization would be consistent with our live imaging data. Alternatively, the vane may be particularly fragile in this species with a long flagellum that may be particularly susceptible to shear forces. Our workflow for characterizing flagellar vanes by cryoET provides a starting point for determining their molecular composition by *in situ* structural biology approaches (23, 24) and thereby for testing their putative homology across Choanozoa.

In contrast to the vanes found in other flagellates, such as species with an excavate-like morphology where the vane is an intra-flagellar structure supported by paraxial lamella (25), the choanoflagellate vane is a fibrillose extra-flagellar structure (Fig. 6) (18, 19). Vanes of similar appearance and structure as those found in choanoflagellates are found in all sponges in which it has been examined (9, 10). As is the case in choanoflagellates, the vane is necessary for the functioning of the sponge pump (11), and thus likely to be omnipresent in sponges. There are many other similarities in cell structure between sponge choanocytes and choanoflagellates (3) and the flagellum motor arrangement in choanoflagellates is closer to metazoans than to those of other unicellular organisms (3, 26), supporting the idea that the collar-and-vane complex was present in in the last common ancestor of Choanozoa (3). It has further been argued that the common occurrence of cells with a collar-flagellum complex (but no vane) in animals, sometimes with a pumping function (27–29), is consistent with a possible derivation from ancestral collar cells (3). However, there are also some structural differences between choanoflagellates and sponge choanocytes that may reflect adaptations to solitary versus multicellular lifestyles, but may also suggest that the homology of the collar-and-vane complex should not be taken for granted (9, 30). We conclude that the vane is an ancient trait of choanoflagellates, which, in turn, is a necessary (but not sufficient) condition for homology with the sponge choanocyte vane. The evidence we present here on the widespread presence and function of choanoflagellate flagellar vanes may provide a steppingstone to resolve the homology of the collar-vane complex, and thereby the evolutionary significance of the collar cell type in animal evolution. (22, 23)

## Methods

### Cultures

The three strains of choanoflagellates were isolated from intertidal sediments at Roberts Bay on Vancouver Island, BC, Canada (*Stephanoeca* sp. RB3-6, Choanoflagellatea sp. RB5-1), and a saltern (salinity 93 ppt) near Eilat, Israel (*Salpingoeca* sp. C3C). Laboratory cultures were maintained at 35 ppt and room temperature. An autoclaved wheat grain was added to the cultures to promote growth of the co-cultured bacterial food source.

### 18S rRNA gene sequencing

To create cell pellets for the three species, 100 mL of the culture was centrifuged in two steps at 13000 x g at 4 °C. DNA was extracted using the DNeasy PowerSoil Pro kit (QIAGEN) and the 18S rRNA gene was amplified by PCR with the primers 42F/1747R for *Salpingoeca* sp. C3C and *Stephanoeca* sp. RB3-6, and with the primers EukA/1055R for Choanoflagellatea sp. RB5-1 (28, 29). Amplification products were purified using the NZYGelpure kit (NZYTech), cloned using the TOPO-TA Cloning kit (Invitrogen). Positive clones were sequenced by Eurofins Genomics (Ebersberg, Germany) via Sanger sequencing, with one read each for the forward and reverse M13 primers. The resulting sequences were base called using phred (30), assembled with phrap (31) and the consensus sequence was exported with consed. Further details in *SI Appendix*.

### Phylogenetic tree reconstruction

We built an 18S rRNA gene alignment consisting of the three new sequences we obtained and a selection of sequences representing the breadth and depth of choanoflagellate diversity. Members of Metazoa (animals) and Filasterea were used as outgroups (*SI Appendix* Table S1).

The alignment was generated manually in BioEdit, ambiguously aligned positions were manually trimmed following secondary structure models for the 18S rRNA (32), and a maximum-likelihood phylogenetic tree was inferred with RaxML (33) with the automatic MRE-based bootstrapping criterion. The tree was visualized and edited with iTOL (34). Further details in *SI Appendix*.

### Live imaging

Living cells were recorded in small (∼500 µl) observation chambers fixed on a microscopic slide using either a Nikon Ti2-A microscope with a 100x DIC objective and equipped with a Digital Sight 10 camera, or an Olympus IX71 inverted microscope with an Olympus U Plan FL N 100X/1.30 oil phase-contrast objective and equipped with a Phantom Camera (Miro LAB 320). Recording of cells attached to a surface were made at frame rates between 100-500 frames per second. Videos were analyzed using ImageJ (35). Flagellar beat frequencies were recorded in 11-13 individuals of each species.

To attempt further live visualization of the flagellar vane, cells were stained with poly-L-lysine conjugated to Alexa Fluor 546 and examined in a widefield fluorescence microscope (detailed methods in *SI Appendix)*.

### Scanning electron microscopy

Cells were fixed either with a mixture of osmium tetroxide and DMSO or glutaraldehyde (all three species were prepared with both fixatives; representative images are shown in Fig. 3). Following fixation and washing, cells were dehydrated in a graded ethanol series and critical point dried in liquid carbon dioxide. They were sputter-coated with iridium and observed on a scanning electron microscope. Further details in *SI Appendix*.

### Cryo-electron tomography

Samples were prepared either by incubating cultures on Quantifoil® SiO₂ R2/2 Au EM grids for 48–72 h or by directly applying cultures to Quantifoil® R2/2 Cu EM grids, followed by plunge-freezing in liquid ethane using a Leica EM GP2. Tilt series were acquired on a Glacios transmission electron microscope (Thermo Fisher Scientific) operated at 200 kV and equipped with a Falcon 4i direct electron detector and Selectris X energy filter using a dose-symmetric scheme (−60° to +60°, 2° increments), typically at a total dose of 140 e⁻/Å² (45.75 e⁻/Å² for the tomograms shown in Fig. 6d-e, S3h-i), defocus values of −3.5 to −8 µm, and pixel sizes of 4.09 or 3.24 Å. Following motion correction in Warp (36), weighted-back-projected 4x binned tomograms were reconstructed in IMOD (37), denoised using CryoCARE (38) segmented using Amira and MemBrain (39), and visualized in UCSF ChimeraX (40). Further details are provided in the SI Appendix.

### Data and Resource availability

Representative tomograms have been deposited at the Electron Microscopy Data Bank (EMDB), as follows: EMD-101115 (*Stephanoeca* sp. strain RB3-6, Fig. 6a), EMD-101116 (*Stephanoeca* sp. strain RB3-6, Fig. 6b), EMD-101117 (*Salpingoeca* sp. strain C3C, Fig. 6c), EMD-101118 (*Salpingoeca* sp. strain C3C, Fig. 6d), EMD-101119 (Choanoflagellatea sp. strain RB5-1, Fig. 6e), and EMD-101120 (Choanoflagellatea sp. strain RB5-1, Fig. 6f). All three strains have been deposited in the Culture Collection of Algae and Protozoa (Oban, United Kingdom) with the accession numbers CCAP 2955/1 (Choanoflagellatea sp. RB5-1), CCAP 2984/6 (*Salpingoeca* sp. C3C) and CCAP 2986/1 (*Stephanoeca* sp. RB3-6). Ribosomal 18S sequences have been deposited in GenBank with the identifiers PZ267211 (Choanoflagellatea sp. RB5-1), PZ267210 (*Salpingoeca* sp. C3C) and PZ267209 (*Stephanoeca* sp. RB3-6).

## Acknowledgements

We thank Aharon Oren (the Hebrew University of Jerusalem) for collecting the samples in Eilat, and Salt of the Earth Ltd. for allowing access to the Eilat salterns, Barry Leadbeater for extensive advice on the lorica morphology of strain RB3-6 and its generic assignment, Alastair Simpson (Dalhousie University) for general support and NSERC Discovery grant 298366-2019 for stipend support of YE, Ryan Gawryluk (University of Victoria) and NSERC New Frontiers in Research Fund grant NFRFE-2020-01554 for funding support of YE, and Iñaki Ruiz-Trillo (Institut de Biologia Evolutiva, CSIC-Universitat Pompeu Fabra) for supporting CB through ERC grant 101097659 (MISSINGRELATIVES). DdH and FW were supported by the European Molecular Biology Laboratory. We acknowledge the EMBL Grenoble EM Facility for instrument access and support, and the EMBL EM core facility for computational infrastructure access. This work was further supported by grants from the Human Frontiers Science Program (https://doi.org/10.52044/HFSP.RGP0142024.pc.gr.194162), the European Research Council (ERC) under the European Union’s Horizon 2020 research and innovation programme (grant agreement No. 949745) from the Departament de Recerca i Universitats de la Generalitat de Catalunya (exp. 2021 SGR 00751), and from the grants QC2021-007134-P and PID2023-152955NA-I00 funded by MICIU/AEI/10.13039/501100011033 and by ERDF/EU.

## Authors’ contributions

YE: isolation of strains and live imaging; SS: live imaging, video enhancement, live staining; TK: conceived the idea, video analyses, writing first draft; DJR, CS, MS and CB: SEM imaging, live staining, 18S sequencing and phylogenetic tree reconstruction; DdH, FW: Cryo-electron tomography. All authors commented and edited the manuscript.

## Supplementary information

### Supplementary methods

#### 18S rRNA gene sequencing

Samples of 100 mL each were used for 18S cloning of Choanoflagellatea sp. RB5-1, *Salpingoeca* sp. C3C, and *Stephanoeca* sp. RB3-6 (for Choanoflagellatea sp. RB5-1: four non-vented cap 25 cm^2^ flasks with a volume of 25 mL each were combined together; for *Salpingoeca* sp. C3C and *Stephanoeca* sp. RB3-6: one non-vented cap 75 cm^2^ flask with a volume of 100 mL was used for each strain). To create cell pellets for each culture, 100 mL of the culture was split into two 50 mL tubes and centrifuged for 15 minutes at 13000 x g at 4 °C. Next, the supernatant was removed from both tubes, the cells were resuspended and combined into a single tube and centrifuged again for 5 minutes at 13000 x g at 4 °C. DNA was extracted using the DNeasy PowerSoil Pro kit (QIAGEN) following the manufacturer’s instructions. The 18S rRNA gene was amplified by PCR with universal eukaryotic primers 42F/1747R (CTCAARGAYTAAGCCATGCA-5’ - CCTTCYGCAGGTTCACCTAC-3’) for *Salpingoeca* sp. C3C and *Stephanoeca* sp. RB3-6, and with primers EukA/1055R (AACCTGGTTGATCCTGCCAGT - ACGGCCATGCACCACCACCCAT) for Choanoflagellatea sp. RB5-1(1, 2). Amplification products were purified using the NZYGelpure kit (NZYTech), cloned using the TOPO-TA Cloning kit (Invitrogen) and transformed into *E. coli* cells with LacZα-complementation. Positive clones were selected and amplified by PCR with vector-specific primers M13F-M13R (GTAAAACGACGGCCAGT - CAGGAAACAGCTATGAC). Sequencing was performed by Eurofins Genomics (Ebersberg, Germany) via Sanger sequencing, with one read each for the forward and reverse M13 primers. The resulting sequences were base called using phred (3) with the parameters ‘-trim_alt “” -trim_cutoff 0.01’ and assembled with phrap (4) with the parameter ‘-repeat_stringency 0.4’ and the consensus sequence was exported with consed. Sequences have been deposited in GenBank with the identifiers PZ267211 (Choanoflagellatea sp RB5-1), PZ267210 (*Salpingoeca* sp C3C) and PZ267209 (*Stephanoeca* sp. RB3-6).

#### Phylogenetic tree reconstruction

We built an 18S rRNA alignment consisting of the three new sequences we obtained and a selection of sequences representing the breadth and depth of choanoflagellate diversity. Members of Metazoa (animals) and Filasterea were used as outgroups. For taxa with transcriptome or genome data available in EukProt (5), a complete 18S rRNA transcript sequence was extracted from the assembled transcriptome contigs or genome shotgun sequences and was used to replace the corresponding GenBank sequence to ensure the best possible 18S rRNA transcript coverage and sequence quality (Table S1).

The alignment was generated manually in BioEdit version 7.2.5 (6). Ambiguously aligned positions were manually trimmed following secondary structure models for the 18S rRNA (7). Next, a maximum-likelihood phylogenetic tree was inferred with RAxML version 8.2.10 (8) using the GTRGAMMA model, and statistical support at internal nodes was estimated with 250 replicates of the automatic MRE-based bootstopping criterion. Finally, the tree was visualized and edited with iTOL (9).

#### Live cell imaging with PLL-AF546

To visualize the flagellar vane of three choanoflagellate species (Choanoflagellatea sp. RB5-1*Salpingoeca* sp. C3C, and Choanoflagellatea sp. RB5-1), live cells were stained using poly-L-lysine (Sigma-Aldrich, cat. no. P5899) conjugated to Alexa Fluor 546 succinimidyl ester (Invitrogen, cat. no. A20002; PLL-AF546). Because the composition of the flagellar vane is unknown, PLL-AF546 was tested as a potential probe for its ability to bind to negatively charged surfaces and label a broad range of cell-surface structures with diverse biochemical compositions (10). It can also be used on live cells, avoiding fixation that could damage the vane.

Cells of each species were seeded directly onto the glass bottom of imaging dishes (Thermo Fisher Scientific, cat. no. 150680) pretreated with poly-L-lysine to promote cell attachment. To concentrate the low-density cultures of *Stephanoeca* sp. RB3-6 and Choanoflagellatea sp. RB5-1, 1 mL of each culture was centrifuged at 5,000xg for 5 min before seeding. Before staining, all samples were observed under the microscope to confirm the presence of cells in optimal conditions. Cells were then stained with a 0.1 mg/ml PLL-AF546 dye solution prepared in artificial seawater (ASW, 35 ppt), incubated for 15 mins at room temperature, washed once with ASW (35 ppt) for 5 mins, and observed under a fluorescence microscope. Imaging was performed using an Axio Observer 7 inverted fluorescence microscope equipped with a Plan-Apochromat 63x/1.4 NA DIC M27 oil-immersion objective, filters (excitation: 538-562 nm; emission: 570-640 nm) and a Hamamatsu HDCam C13440-20CU camera. Images were acquired using ZEN blue software and processed using Fiji software (11).

#### Scanning electron microscopy

Glutaraldehyde fixation: cells were fixed with 2.5% glutaraldehyde for 3 hours at room temperature and then seeded on membranes with 0.8 μm pores (WHA10417301, MERCK Chemicals and Life Science) via vacuum filtering.

Osmium tetroxide fixation: cells were concentrated by centrifugation at 5000 x g for 5 minutes at RT, then seeded on poly-L-lysine-treated glass coverslips for 1 hour. They were washed two times with artificial seawater at 35 ppt, incubated for 30 minutes at room temperature in a mixture of 0.01% DMSO and 0.8% osmium tetroxide solution in artificial seawater at 35 ppt. Following fixation, they were washed twice with distilled water.

Following both types of fixations above, the samples were dehydrated through a graded ethanol series of 20%, 30%, 50%, 70%, 80%, 90%, 95% and 100%, and critical point dried with liquid carbon dioxide in a Leica EM CPD300 unit (Leica Microsystems, Austria). The dried filters were mounted on stubs with colloidal silver and then were sputter-coated with iridium in a Q150R S automated sputter coater (Quorum Technologies, Ltd.). They were observed with a Hitachi SU8600 field emission scanning electron microscope (Hitachi High Technologies Co., Ltd., Japan) in the Electron Microscopy Service of the Institute of Marine Science (ICM-CSIC), Barcelona.

#### CryoET sample preparation data collection, analysis and statistics

Samples were prepared using two different approaches during two independent plunge-freezing sessions per culture. EM grids (Quantifoil® Silicon Dioxide R2/2 on 200 gold mesh finder grids for preparation 1 and Quantifoil® R 2/2 on 200 copper mesh for preparation 2) were plasma cleaned under controlled atmosphere (90% Argon, 10% Oxygen) for 1 minute using a Fischione 1070 Plasma Cleaner. For preparation 1, grids were placed in a cell culture imaging dish (µ-Dish 35 mm, low Glass Bottom, Ibidi) and exposed to UV for 15 minutes. 2 ml of exponentially growing choanoflagellate cultures were added to the dish and cells were incubated at 20°C. After 48-72 hours, grids were inspected and when sufficient cells had settled onto the grids, they were picked up with tweezers and mounted into the humid chamber of the plunge freezer (Leica EM GP2), kept at 8°C and 95% humidity. A volume of 2 µl of 10 nm Protein A coated gold beads (Cytodiagnostics) at a 1:5 ratio in artificial seawater was then applied. For preparation 2, cells were pipetted directly from a culture and mixed 1:7 with the same gold beads. 3.5 µl of the mixture was then directly applied to grids mounted in the plunge freezer under the same conditions with 1 μl of seawater applied to the backside of the grid. In both preparations, grids were sensor blotted from the backside for 4-6 seconds and plunged into liquid ethane.

Cryo-electron tomography data was collected from 11 grids using a Glacios TEM (Thermo Fisher Scientific, Waltham, MA, USA), operated at 200 kV, equipped with a Falcon4i direct electron detector and a SelectrisX energy filter using Tomography 5 software (TFS), see Methods for acquisition parameters and analysis.

Flagella were located by low-magnification 2D screening, which was limited in species-specific ways: in *Stephanoeca* sp. RB3-6 the silica lorica retained water during blotting, leaving thick ice around the cell body and proximal flagellum, so flagella were generally only visible towards the distal tip where the ice thinned. Choanoflagellatea sp. RB5-1 cultures reached lower cell density and a lower choanoflagellate-to-bacterium ratio than the other two species, and bacteria formed patches on the frozen grid that could not be distinguished from cells at low magnification as well as obstructing thin foil regions around the flagellum, which are necessary for tracking during data collection.

Of 217 tilt series acquired, 51 were excluded before analysis due to low quality (tracking issues or too thick ice). Of the 166 reconstructed tomograms, 44 contained no flagellum leaving 122 to analyze: 26 tomograms of 6 C3C cells, 25 of 18 *Stephanoeca* sp. RB3-6 cells and 71 of 30 Choanoflagellatea sp. RB5-1 cells (Table S3). The proportion of tomograms containing no flagellum was far higher for *Stephanoeca* sp. RB3-6 (25 of 50) than for *Salpingoeca* sp. C3C (4 of 30) or Choanoflagellatea sp. RB5-1 (15 of 86), consistent with the difficulty distinguishing flagella in thick ice due to the lorica. Each tomogram was scored to indicate presence or absence of a vane (Table S4).

### Supplementary results

#### Live cell imaging with PLL-AF546

PLL-AF546 highlighted the presence of various extracellular coverings across the three species but did not reveal a flagellar vane. In detail, this dye negatively affected the physiology of *Salpingoeca* sp. C3C. After staining, many cells had lost their flagellum, were enlarged, and had deformed into a more oval shape despite previously having a typical morphology. Staining was most intense in an extracellular envelope surrounding the cell body and partially covering the collar, while the flagella were only faintly stained in cells that retained them (Fig. S1a). An additional external covering, potentially a theca, was visible only in some focal planes of the z-stacks and is therefore not clear in the single plane shown. No flagellar vane was observed. In stained *Stephanoeca* sp. RB3-6, the lorica was visible. Neither the cell body nor the flagellum emitted strong fluorescence (Fig. S1b). In addition, PLL-AF546 did not stain the flagella and the flagellar vane of Choanoflagellatea sp. RB5-1 and only highlighted the presence of an external cellular structure that wraps around the entire cell body (Fig. S1c). Overall, this dye produced intense staining of extracellular coverings, while the flagella were only faintly visible in some cells and no flagellar vane was detected. We conclude that PLL-AF546 might not bind sufficiently to the flagellar vane and that the widefield microscope lacks sufficient resolution or sensitivity to resolve the vane or detect a weak fluorescent signal.

**Figure S1.**
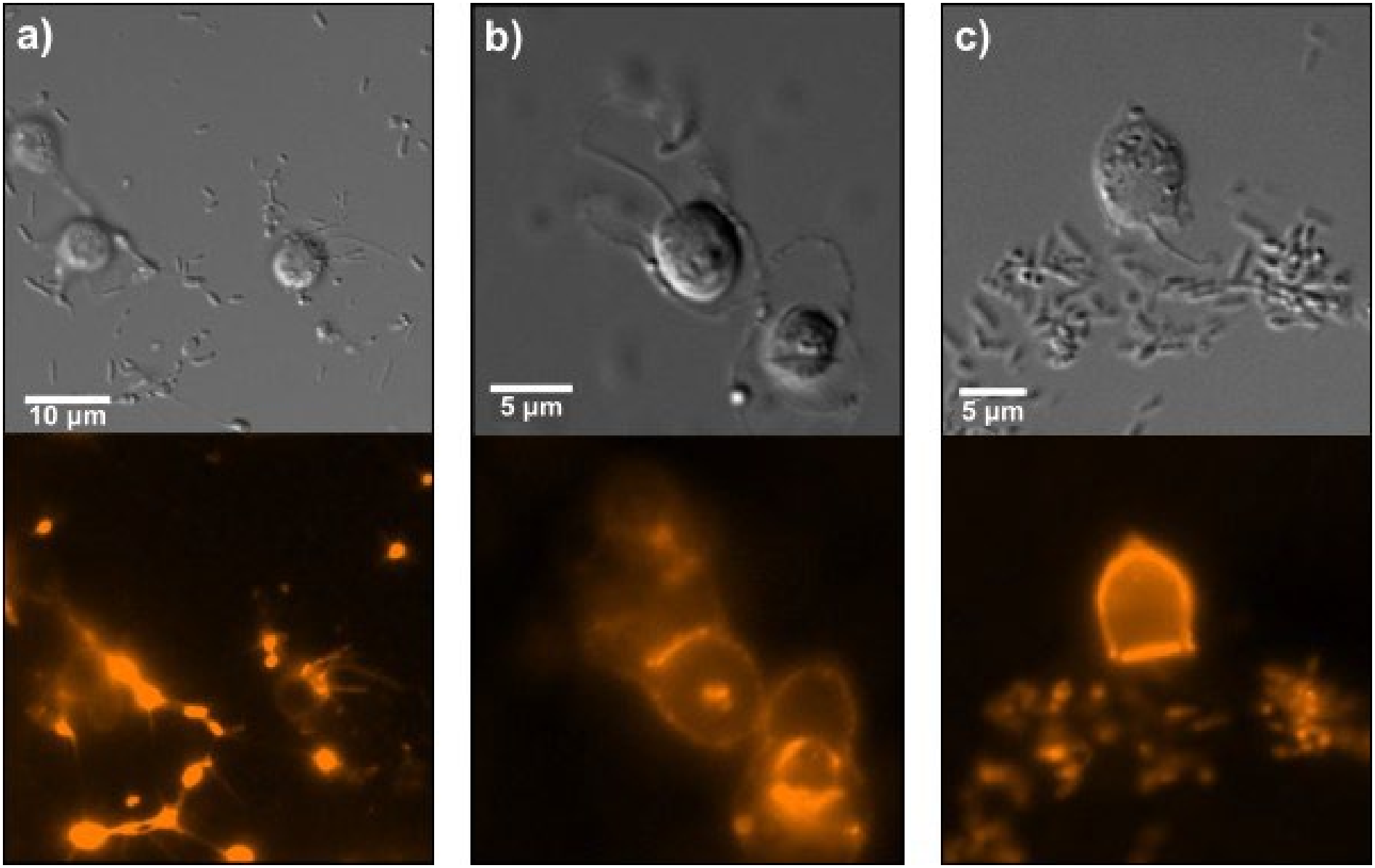
DIC and fluorescence light microscopy imaging of 3 choanoflagellate species. a) *Salpingoeca* sp. C3C; b) *Stephanoeca* sp. RB3-6; c) and d) Choanoflagellatea sp. RB5-1. Panels on the top row were acquired using DIC, and panels on the bottom are the same sample with fluorescence imaging for the PLL-AF546 dye. While the flagella of all species can be seen in the DIC images, the flagella did not appear clearly in any of the fluorescently stained cells.

**Fig. S2.**
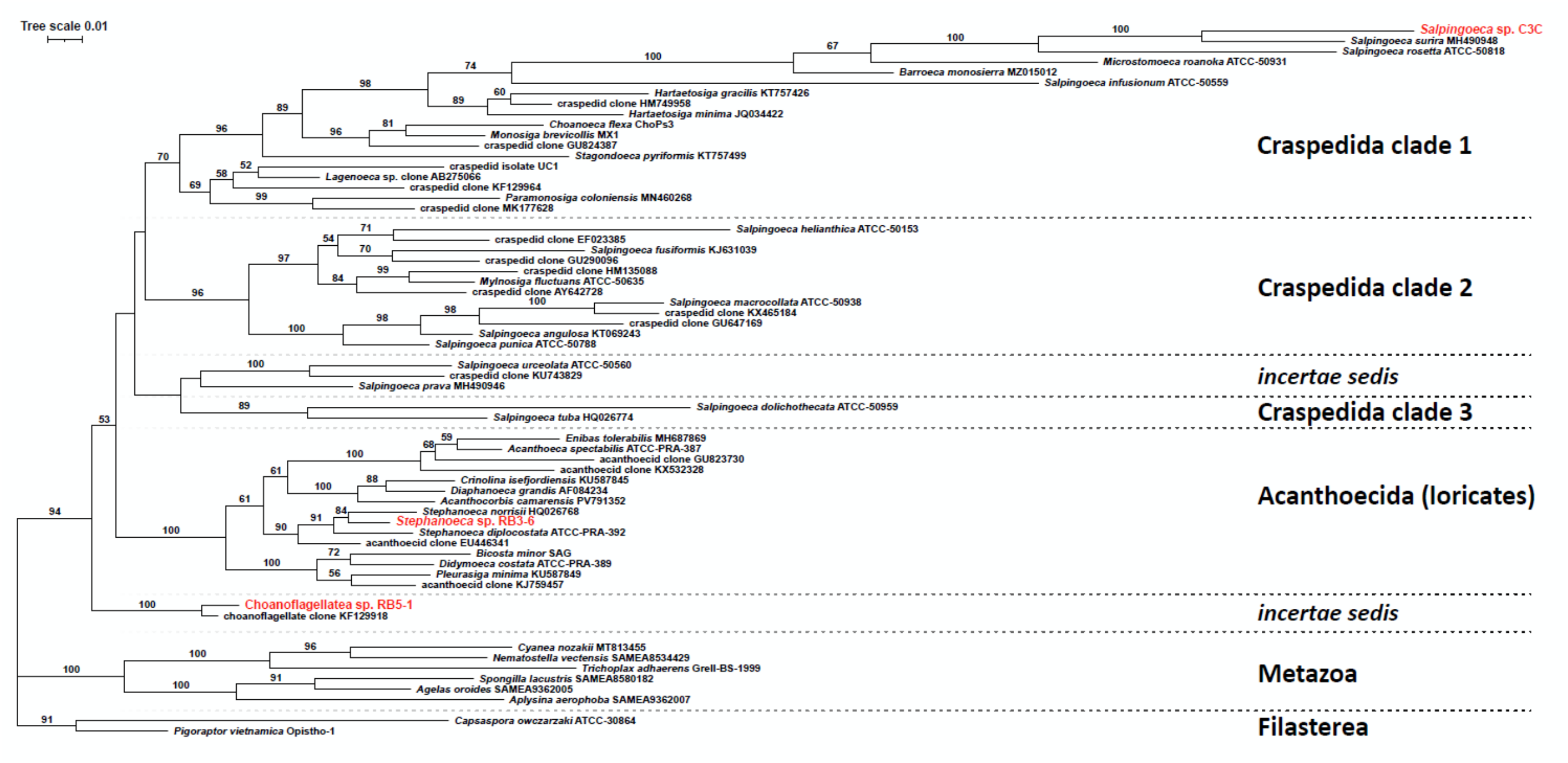
Phylogenetic tree of choanoflagellates including the three new strains in this study (red). This is a maximum likelihood tree based on the 18S small subunit ribosomal gene sequence (1600 unambiguously aligned positions). Bootstrap support values above 50% are shown at each node (250 replicates). *Stephanoeca* sp. RB3-6 is found with high support within loricates (Acanthoecida), *Salpingoeca* sp. C3C is found with high support within craspedids (specifically in clade 1), and Choanoflagellatea sp. RB5-1, together with a sequence from an environmental clone, does not show strong support for being placed inside any of the described lineages of choanoflagellates, and is instead more likely to branch independently from them. Metazoa (animals) and Filasterea are used as outgroups. Branch length represents substitutions per site.

**Table S1.** Data sources for the construction of Fig. 2 and Fig S2.

| **sequence label in the figure** | **isolate / clone name** | **origin of the sequence** |
|---|---|---|
| *Salpingoeca* sp. C3C | isolate C3C | **this study** |
| *Salpingoeca surira* MH490948 | isolate HFCC-1244 | NCBI - MH490948 |
| *Salpingoeca rosetta* ATCC-50818 | isolate ATCC-50818 | 18S manually extracted from contig comp127_c0_seq1 (transcriptome) |
| *Microstomoeca roanoka* ATCC-50931 | isolate ATCC-50931 | 18S manually extracted from contig GGON01013935 (transcriptome) |
| *Barroeca monosierra* MZ015012 | isolate ML-2.1 | NCBI - MZ015012 |
| *Salpingoeca infusionum* ATCC-50559 | isolate ATCC-50559 | 18S manually extracted from contig GGOW01028364 (transcriptome) |
| *Hartaetosiga gracilis* KT757426 | isolate ATCC-50454 | NCBI - KT757426 |
| craspedid clone HM749958 | environmental clone BLACKSEA_cl_56 | NCBI - HM749958 |
| *Hartaetosiga minima* JQ034422 | isolate IOW73 | NCBI - JQ034422 |
| *Choanoeca flexa* ChoPs3 | isolate ChoPs3 | 18S manually assembled from contigs DN12686_c28_g5_i1, DN12686_c28_g3_i1 and DN12686_c28_g5_i1 (transcriptome) and NCBI sequence MW355010 |
| *Monosiga brevicollis* MX1 | isolate MX1 | 18S manually assembled from contig ABFJ01001235 (genome) and NCBI sequence KM387288 |
| craspedid clone GU824387 | environmental clone BCA5F14RM1F07 | NCBI - GU824387 |
| *Stagondoeca pyriformis* KT757499 | isolate Carr-2015 | NCBI - KT757499 |
| craspedid isolate UC1 | isolate UC1 | 18S manually extracted from contig NODE_219 (single-cell amplified genome) |
| *Lagenoeca* sp. clone AB275066 | environmental clone DSGM-66 | NCBI - AB275066 |
| craspedid clone KF129964 | environmental clone ST3960.123 | NCBI - KF129964 |
| *Paramonosiga coloniensis* MN460268 | isolate HFCC-244 | NCBI - MN460268 |
| craspedid clone MK177628 | environmental clone DDI204.fa | NCBI - MK177628 |
| *Salpingoeca helianthica* ATCC-50153 | isolate ATCC-50153 | 18S manually extracted from contig GGOJ01002140 (transcriptome) |
| craspedid clone EF023385 | environmental clone Amb_18S_720 | NCBI - EF023385 |
| *Salpingoeca fusiformis* KJ631039 | isolate Jeuck-2014 | NCBI - KJ631039 |
| craspedid clone GU290096 | environmental clone TKR07M.45 | NCBI - GU290096 |
| craspedid clone HM135088 | environmental clone STFeb_136 | NCBI - HM135088 |
| *Mylnosiga fluctuans* ATCC-50635 | isolate ATCC-50635 | 18S manually assembled from contigs GGOI01016456 and CL6Contig26 (transcriptome) |
| craspedid clone AY642728 | environmental clone PG5.16 | NCBI - AY642728 |
| *Salpingoeca macrocollata* ATCC-50938 | isolate ATCC-50938 | 18S manually extracted from contig GGOT01027175 (transcriptome) |
| craspedid clone KX465184 | environmental clone OL67 | NCBI - KX465184 |
| craspedid clone GU647169 | environmental clone AP_dino18S-4 | NCBI - GU647169 |
| *Salpingoeca angulosa* KT069243 | isolate Nitsche-2015 | NCBI - KT069243 |
| *Salpingoeca punica* ATCC-50788 | isolate ATCC-50788 | 18S manually extracted from contig GGOZ01023147 (transcriptome) |
| *Salpingoeca urceolata* ATCC-50560 | isolate ATCC-50560 | 18S manually extracted from contig GGOY01016130 (transcriptome) |
| craspedid clone KU743829 | environmental clone 08D30P80 | NCBI - KU743829 |
| *Salpingoeca prava* MH490946 | isolate HFCC-1254 | NCBI - MH490946 |
| *Salpingoeca dolichothecata* ATCC-50959 | isolate ATCC-50959 | 18S manually assembled from contig GGOK01037630 (transcriptome) and NCBI sequence KT757472 |
| *Salpingoeca tuba* HQ026774 | isolate Carr-2010 | NCBI - HQ026774 |
| *Enibas tolerabilis* MH687869 | isolate HFCC-1243 | NCBI - MH687869 |
| *Acanthoeca spectabilis* ATCC-PRA-387 | isolate ATCC-PRA-387 | 18S manually extracted from contig GGPA01006942 (transcriptome) |
| acanthoecid clone GU823730 | environmental clone BC95F13RM1D06 | NCBI - GU823730 |
| acanthoecid clone KX532328 | environmental clone o10.5_105 | NCBI - KX532328 |
| *Crinolina isefjordiensis* KU587845 | isolate Nitsche-2016 | NCBI - KU587845 |
| *Diaphanoeca grandis* AF084234 | isolate Adams-1998 | NCBI - AF084234 |
| *Acanthocorbis camarensis* PV791352 | isolate BEAP0094 | NCBI - PV791352 |
| *Stephanoeca norrisii* HQ026768 | isolate Carr-2010 | NCBI - HQ026768 |
| *Stephanoeca* sp. RB3-6 | isolate RB3-6 | **this study** |
| *Stephanoeca diplocostata* ATCC-PRA-392 | isolate ATCC-PRA-392 | 18S manually extracted from contig GGOS01045105 (transcriptome) |
| acanthoecid clone EU446341 | environmental clone UI13C07 | NCBI - EU446341 |
| *Bicosta minor* SAG | isolate SAG | 18S manually assembled from contigs c_000000002043 and c_000000001291 (single-cell amplified genome) |
| *Didymoeca costata* ATCC-PRA-389 | isolate ATCC-PRA-389 | 18S manually extracted from contig GGOQ01030321 (transcriptome) |
| *Pleurasiga minima* KU587849 | isolate Nitsche-2016 | NCBI - KU587849 |
| acanthoecid clone KJ759457 | environmental clone SGYO1506 | NCBI - KJ759457 |
| Choanoflagellatea sp. RB5-1 | isolate RB5-1 | **this study** |
| choanoflagellate clone KF129918 | environmental clone ST3960.053 | NCBI - KF129918 (chimeric) |
| *Cyanea nozakii* MT813455 | isolate RH28 | NCBI - MT813455 |
| *Nematostella vectensis* SAMEA8534429 | biosample SAMEA8534429 | 18S manually assembled from contigs CAKOBB010003872 and CAKOBB010003876 (genome) |
| *Trichoplax adhaerens* Grell-BS-1999 | isolate Grell-BS-1999 | 18S manually assembled from contigs ABGP01001197 an ABGP01001111 (genome) |
| *Spongilla lacustris* SAMEA8580182 | biosample SAMEA8580182 | 18S manually extracted from contig OX442421 (genome) |
| *Agelas oroides* SAMEA9362005 | biosample SAMEA9362005 | 18S manually extracted from contig OX422187 (genome) |
| *Aplysina aerophoba* SAMEA9362007 | biosample SAMEA9362007 | 18S manually extracted from contig CATKZD010000046 (genome) |
| *Capsaspora owczarzaki* ATCC-30864 | isolate ATCC-30864 | 18S manually extracted from contig ACFS02000464 (genome) |
| *Pigoraptor vietnamica* Opistho-1 | isolate Opistho-1 | 18S manually extracted from contig CALSCQ010003390 (genome) |

**Table S2.** Flagella beat frequencies in choanoflagellates and all other flagellates. ^a^Posterior flagellum during feeding; ^b^anterior flagellum.

| **Choanoflagellates** | Beat frequenzy, Hz | Source |
|---|---|---|
| *Salpingoeca punica* (previously known as *Salpingoeca amphoridium*) | 17 | (12) |
| *Hartaetosiga gracilis* (previously known as *Codosiga gracilis*) | 10 | (12) |
| *Stephanoeca diplocostata* | 4 | (12) |
| *Diaphanoeca grandis* | 10 | (13) |
| *Diaphanoeca grandis* | 7.5 | (14) |
| *Monosiga brevicollis* | 50 | (15) |
| *Codosiga botrytis* | 30 | (16) |
| *Mylnosiga fluctuans* (previously known as *Monosiga ovata*) | 14.4 | (17) |
| *Monosiga* sp. | 32.5 | (18) |
| *Stephanoeca* sp. RB3-6 | 22 | This study |
| *Salpingoeca* sp. C3C | 16 | This study |
| Choanoflagellatea sp. RB5-1 | 11 | This study |
| **Average** | **18.7** |  |
| **SD** | **13.1** |  |
| **95 % CL** | **7.7** |  |
| **Other flagellates** |  |  |
| Actinomonas sp | 50 | (16) |
| Monas sp | 50 | (16) |
| Poteriodendron | 45 | (16) |
| Prymnesium parvum | 40 | (19) |
| Prymnesium polylepis | 33 | (19) |
| Prymnesium parvum | 45 | (20) |
| Prymnesium parvum | 45 | (21) |
| Prymnesium polylepis | 80 | (20) |
| Prymnesium polylepis | 38 | (21) |
| Pteridomonas danica | 31.5 | (22) |
| Pteridomonas danica | 40 | (23) |
| Pseudobodo sp. | 27 | (22) |
| Cafeteria roenbergensis | 43 | (22) |
| Paraphysomonas foraminifera | 46 | (22) |
| Paraphysomonas foraminifera | 49 | (23) |
| Protoceratium reticulatum | 46 | (24) |
| Oxyrrhis marina | 68 | (25) |
| Oxyrrhis marina | 65 | (21) |
| Akashiwo sanguinea | 50 | (25) |
| Heterocapsa triquetra | 88 | (25) |
| Karlodinium armiger | 85 | (25) |
| Karlodinium armiger | 69 | (25) |
| Ochromonas sp | 59 | (18) |
| Pseudobodo tremulans | 40 | (18) |
| Isochrysis galbana | 66 | (21) |
| Tetraselmis sp | 44 | (21) |
| Heterosigma akashiwo | 37 | (21) |
| Fibrocapsa japonica | 27 | (21) |
| Pyramimonas octopus | 37 | (21) |
| Chrysophyte sp | 51 | (21) |
| Teleaulax amphioxeia | 49 | (21) |
| Jakoba libera | 37 | (26) |
| Reclinomonas americana | 49 | (26) |
| Kipferlia bialata | 26 | (26) |
| Carpediemonas membranifera | 27 | (26) |
| Malawimonas californiensis | 42 | (26) |
| *Neocolponema saponarium* | 34 | (27)<sup>b</sup> |
| *Colponema vietnamica* | 48 | (27)<sup>b</sup> |
| *Nebulomonas marisrubri* | 28 | (27)<sup>b</sup> |
| *Nibbleromonas kosolapovi* | 56 | (27)<sup>b</sup> |
| **Average** | **47.3** |  |
| **SD** | **15.4** |  |
| **95 % CL** | **4.8** |  |

**Fig S3.**
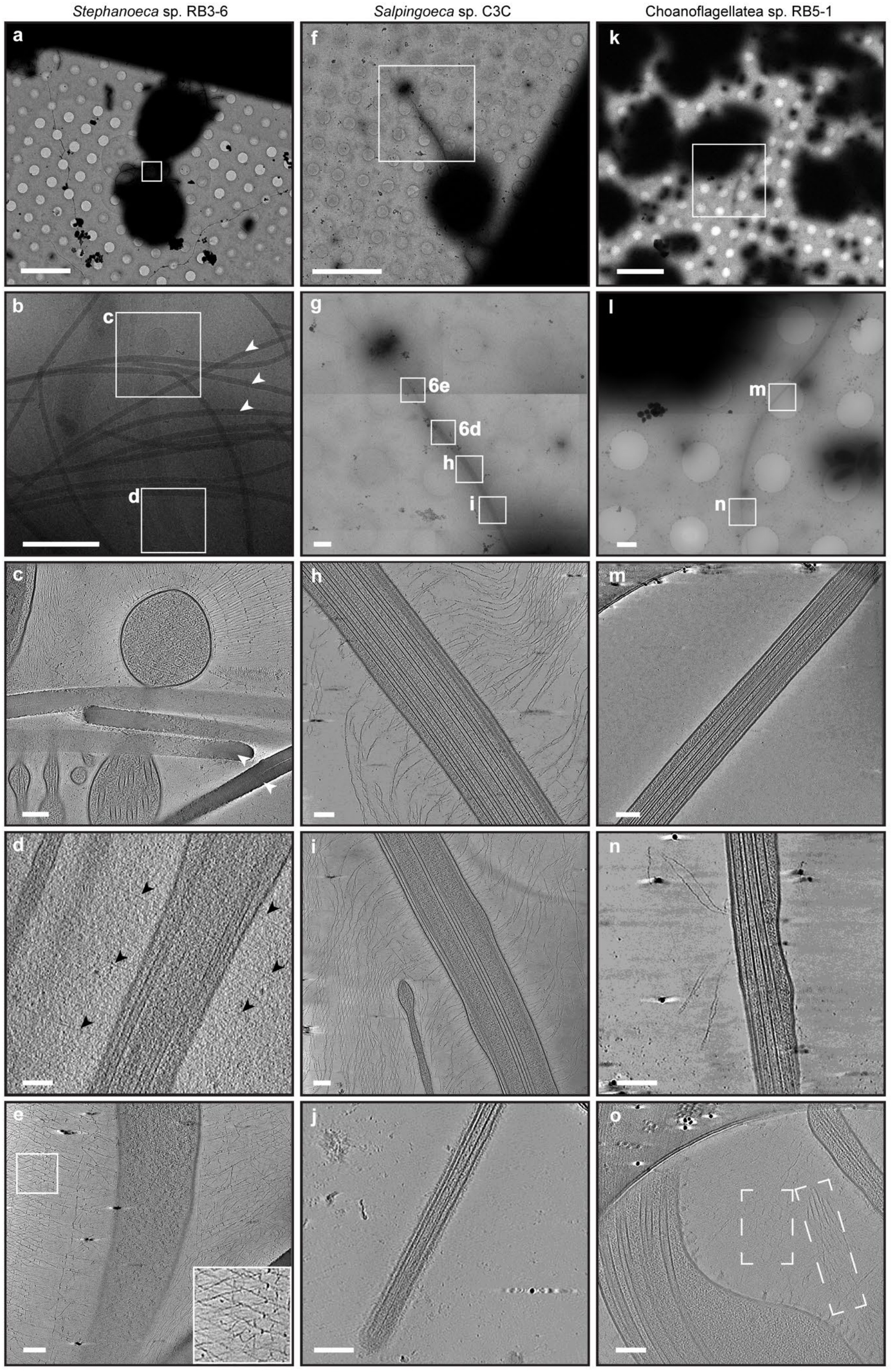
CryoET targeting and additional tomograms. *Stephanoeca* sp. RB3-6 (a–e), *Salpingoeca* sp. C3C (f–j) and Choanoflagellatea sp. RB5-1 (k–o). **a**, **f**, **k**, Low-magnification overviews of grid squares, boxes mark the regions shown in **b**, **g** and **l**. **b**, **g**, **l**, Intermediate-magnification maps, boxes mark tilt-series positions of tomograms shown in **c**, **d**, **h**, **i**, **m**, **n,** and Fig. 6**d-e**. **a-e** In *Stephanoeca* sp. RB3-6 the lorica (white arrowheads) increases ice thickness over the cell and flagellum, so acquisition was confined to thin regions near the lorica edge, mostly at the flagellar tip. **c**, Flagellar tip with radially arranged vane filaments. **d**, Proximal flagellum in thicker ice, representative of the lower contrast of proximal tomograms. Black arrowheads mark loosely arranged vane filaments. **e**, Diamond-shaped vane mesh (inset) more than 2.5 µm from the tip, from a cell different from that in a and b. **h-i**, Further positions along the same flagellum of *Salpingoeca* sp. C3C cell as Fig. 6d, e (boxes in g), with loosely arranged and diamond-shaped vane filaments on both sides of the flagellum. **j**, flagellar tip from a different cell without a resolvable vane. **m, n**, Two positions along the same Choanoflagellatea sp. RB5-1 flagellum (boxes in l), without resolvable surface filaments (**m**) and isolated filaments (**n**). **o**, Small regions of ordered mesh (dashed boxes) with no apparent connection to or alignment with the flagellum. Dark spots with bright halos (j, m–o) are gold fiducials. Scale bars, 10 µm (a, f, k), 1 µm (b, g, l), 100 nm (c–e, h–j, m–o).

**Table S3.** CryoET data acquired for the three choanoflagellate species. Tilt series (TS) were acquired on eleven grids: two for C3C, four for RB36 and five for RB51. *TS set up*: number of stage positions at which acquisition was started. 34 were aborted during acquisition due to tracking issues or because there was no flagellum in the field of view. *Tomograms reconstructed*: of the 183 collected TS, 17 were excluded because TS alignment failed or images were of insufficient quality. *Tomograms with flagellum*: reconstructions in which a flagellum lies within the volume. *Cells*: distinct cells represented by those tomograms, since in some cases several tomograms were recorded along the flagellum of one cell. Rows labelled “all” are species totals, the other rows are individual grids.

| Species | Grid | TS set up | Tomograms reconstructed | Tomograms with flagellum | Cells |
|---|---|---|---|---|---|
| **C3C** | **all** | **39** | **30** | **26** | **6** |
|  | P2e | 12 | 12 | 12 | 2 |
|  | P2f | 27 | 18 | 14 | 4 |
| **RB36** | **all** | **74** | **50** | **25** | **18** |
|  | P2c | 29 | 13 | 1 | 1 |
|  | P1c | 2 | 2 | 2 | 2 |
|  | P1a | 18 | 12 | 8 | 6 |
|  | P1e | 25 | 23 | 14 | 9 |
| **RB51** | **all** | **104** | **86** | **71** | **30** |
|  | P2b | 7 | 3 | 3 | 2 |
|  | P2c | 9 | 8 | 8 | 1 |
|  | P2d | 57 | 44 | 35 | 12 |
|  | P1d | 8 | 8 | 7 | 6 |
|  | P1f | 23 | 23 | 18 | 9 |
| **Total** |  | **217** | **166** | **122** | **54** |

**Table S4.**
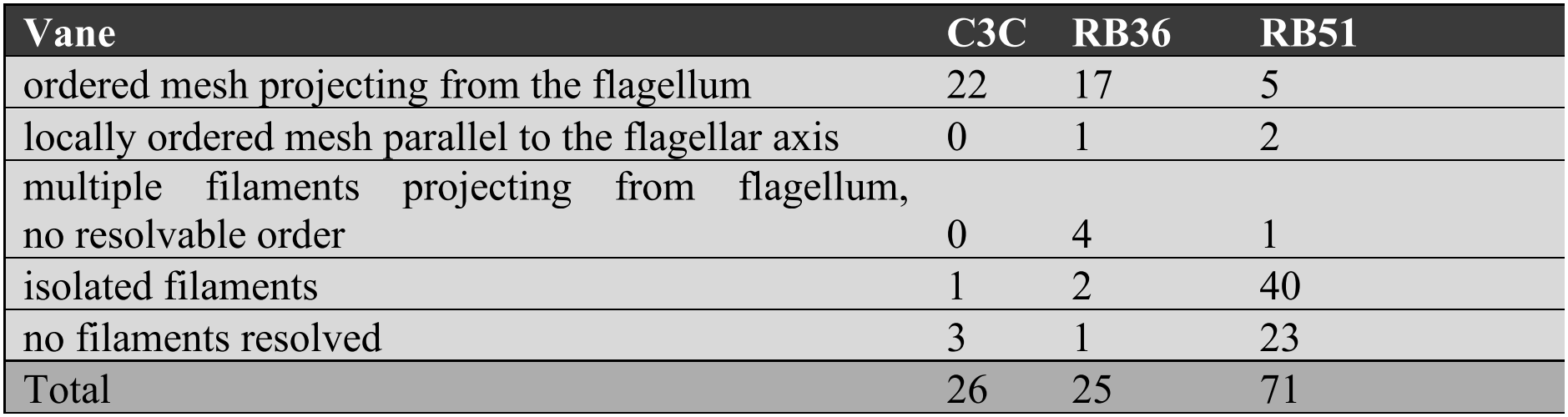
Classification of structures at the flagellar membrane in the 122 tomograms containing a flagellum. Each tomogram was assigned to one class by visual inspection, the classes ordered by decreasing structural order. *Ordered mesh projecting from the flagellum*: a sheet of filaments extending from the flagellar membrane with a resolvable repeating lattice. *Locally ordered mesh parallel to the flagellar axis*: a comparable sheet, running along the flagellum rather than away from it. *Multiple filaments projecting from the flagellum, no resolvable order*: several filaments extending from the flagellar membrane without discernible organization. *Isolated filaments*: one or a few individual filaments at the flagellar surface. *No filaments resolved*: no material detected outside the flagellar membrane. Column totals correspond to the “Tomograms with flagellum” column of Table 1.

## Legends for online movies

**Movie S1.** *Stephanoeca* sp. RB3-6. Live imaging of flagellar vane.

**Movie S2.** *Stephanoeca* sp. RB3-6. Live imaging of flagellar vane. visualizing the 3-dimentional flexing of the flagellar vane.

**Movie S3.** *Salpingoeca* sp. C3C. Live imaging of flagellar vane.

**Movie S4.** Choanoflagellatea sp. RB5-1. Live imaging of flagellar vane.

**Movie S5.** Top views of the three choanoflagellate species, illustrating the different dynamics of the collar in loricate and aloricate species.

**Movie S6.** Cryo-tomogram and corresponding segmentation of a *Stephanoeca* sp. RB3-6 flagellar tip, as shown in Fig. 6b-c. Scale bar, 100 nm.

**Movie S7.** Cryo-tomogram and corresponding segmentation of a *Salpingoeca* sp. C3C flagellum, as shown in Fig. 6e-f. Scale bar, 100 nm.

**Movie S8.** Cryo-tomogram and corresponding segmentation of a Choanoflagellatea sp. RB5-1 flagellum, as shown in Fig. 6h-i. Scale bar, 100 nm.

